# Pannexin 1 deletion alters day-night drinking patterns and bladder size in a sex-dependent manner

**DOI:** 10.64898/2026.12.17.774988

**Authors:** Mahsa Borhani Peikani, Violeta N. Mutafova-Yambolieva

**Affiliations:** Department of Physiology and Cell Biology, University of Nevada Reno School of Medicine, Reno, Nevada, USA

**Keywords:** pannexin 1, bladder, purinergic signaling, water intake, voiding behavior

## Abstract

Pannexin 1 (PANX1) is an ATP-permeable channel implicated in lower urinary tract purinergic signaling and bladder mechanotransduction, yet its role in integrated drinking and voiding behavior across the light-dark cycle remains unclear. We tested whether constitutive *Panx1* deletion alters fluid intake, urinary output, and bladder morphology in a sex-dependent manner. Water intake and urinary output were continuously quantified in male and female wild-type (WT) and *Panx1*^-/-^ mice in metabolic cages across 12-h light and dark phases, and bladder filling volume and mucosal area were measured *ex vivo*. Over 24 h, females consumed more water and drank more frequently than males regardless of genotype but voided smaller volumes per micturition and less total urine. Both WT sexes exhibited robust nocturnal increases in water intake and drinking frequency. In contrast, *Panx1*^-/-^ males lost significant dark-phase predominance in both parameters due to elevated light-phase drinking, whereas *Panx1*^-/-^ females retained nocturnal predominance; consequently, dark-to-light ratios of water intake and drinking frequency were significantly reduced in *Panx1*^-/-^ males but not females. *Panx1* deletion also caused male-specific increases in bladder filling volume and mucosal area. Conversely, diurnal urinary output remained largely preserved, with both WT and *Panx1*^-/-^ males maintaining nocturnal predominance in urine volume and voiding frequency. Overall, *Panx1* deletion had greater impact on drinking rhythms and bladder morphology than on urinary output. These findings identify PANX1 as a sex-dependent regulator of daily drinking patterns and bladder capacity, demonstrating that distinct regulatory mechanisms govern fluid intake, bladder size, and urinary output across the light-dark cycle.

**New & Noteworthy:** This study provides the first characterization of light-dark drinking and voiding rhythms in male and female *Panx1*^-/-^ mice. Constitutive *Panx1* deletion abolishes normal nocturnal drinking rhythmicity and markedly increases bladder capacity and mucosal area selectively in males, whereas females remain largely unaffected. Despite these behavioral and structural changes, diurnal patterns of urinary output are largely preserved, demonstrating that alterations in drinking behavior and bladder morphology can occur without corresponding disruption of micturition rhythms.

## INTRODUCTION

Maintenance of body fluid homeostasis requires coordinated regulation of water intake and urinary excretion (1). In mammals, both processes exhibit pronounced circadian variation that aligns fluid balance with predictable daily fluctuations in activity, metabolism, and environmental demands (2, 3). In nocturnal rodents, water consumption occurs predominantly during the active dark phase and coincides with daily rhythms in locomotor activity, feeding behavior, and voiding (2, 4, 5). These rhythms are shaped by interactions among the central circadian clock, behavioral arousal, neuroendocrine mechanisms, and peripheral organs, including the kidneys and lower urinary tract (3, 5). Daily oscillations in urine production, electrolyte excretion, and renal transporter expression further indicate that urinary output is governed by mechanisms extending beyond behavioral patterns of water consumption (6, 7). Together, these observations demonstrate that water intake and urinary excretion are tightly integrated but are also regulated by distinct physiological mechanisms across the light-dark cycle.

Pannexin 1 (PANX1) is a widely expressed membrane channel that mediates the release of ATP and other small signaling molecules (8, 9). Within the urinary bladder, PANX1 is enriched in the bladder mucosa, including the urothelium and lamina propria, where it serves as a major mechanosensitive, non-vesicular pathway for ATP release during bladder distention (10, 11), and may also influence extracellular ATP metabolism (12). Extracellular ATP is a key mediator of bladder mechanotransduction, acting on purinergic receptors across urothelial cells, suburothelial sensory afferents, interstitial cells, and detrusor smooth muscle to modulate sensory signaling, detrusor contractility, and the micturition reflex (13, 14). Studies using genetic deletion and pharmacological inhibition have shown that PANX1 contributes substantially to stretch-evoked urothelial ATP release and shapes bladder responses to mechanical distention (10, 11), suggesting that PANX1 participates in normal lower urinary tract function and may influence voiding behavior *in vivo*.

Despite growing interest in PANX1 signaling in the urinary tract, its contribution to integrated diurnal patterns of water intake and urinary output has not been established. Moreover, emerging evidence indicates that PANX1 signaling exhibits pronounced sex-dependent biological effects across multiple physiological systems, including neuropathic pain and immune signaling, cerebral blood flow regulation and ischemic injury, and skeletal muscle regeneration (15–18). Whether PANX1 regulates 24-hour fluid intake, micturition patterns, or bladder morphology in a sex-dependent manner under basal physiological conditions remains unknown. Therefore, the objective of the present study was to characterize 12-h light- and dark-phase water consumption and urinary output alongside body weight and *ex vivo* bladder morphometrics in male and female wild-type C57BL/6J and *Panx1*^-/-^ mice. By evaluating both sexes across complete 24-hour cycles, we sought to determine whether constitutive *Panx1* deletion alters diurnal drinking rhythms, micturition dynamics, or structural bladder capacity in a sex-specific manner.

## METHODS

### Animals

This study was carried out in mature adult (22-32 weeks old) male and female C57BL/6J mice (wild-type, WT, controls) and male and female Pannexin 1 knockout (*Panx1*^-/-^) mice. WT mice were purchased from The Jackson Laboratory (Bar Harbor, ME, USA; JAX stock #000664), whereas the *Panx1*^-/-^ line was generated in-house by crossing B6;129-Casp4*Panx1* (JAX stock #026021) with B6.C-Tg(CMV-cre)1Cgn/J (JAX stock #006054) mice from The Jackson Laboratory, as described previously (12). Successful deletion of the *Panx1* gene in each **knockout mouse was confirmed by Transnetyx (Cordova, TN, USA) using real**-time PCR. Mice were housed in humidity- and temperature-controlled rooms under a 12:12-h light–dark cycle (lights on at 7:00, lights off at 19:00) and provided with water and standard chow *ad libitum*.

### Ethical Approval

Animals were maintained and experiments were performed in accordance with the *National Institutes of Health Guide for the Care and Use of Laboratory Animals* and were approved by the Institutional Animal Care and Use Committee at the University of Nevada, Reno (Protocol number: 20-09-1077-2).

### Metabolic Cage Measurements

Drinking and voiding rhythms were assessed in metabolic chambers using a Comprehensive Laboratory Animal Monitoring System (OxyMax/CLAMS-WC; Columbus Instruments, Columbus, OH, USA), as described previously (19). The cage floor was equipped with a dual-layer metal mesh system designed to retain feces while allowing urine to pass through for collection. Ground standard chow was provided via a feeder, and water was supplied through a sipper connected to a pump that recorded drinking events when activated by the mouse, allowing precise measurement of water intake. WT and *Panx1*^-/-^ mice were individually housed in clean metabolic cages under controlled temperature and humidity with continuous ventilation. To minimize stress associated with metabolic cage housing, mice underwent a 3-day acclimation protocol consisting of exposure periods of 1 h, 4 h, and 8 h on consecutive days. The acclimation period was followed by 2-3 consecutive 24-h recording periods. While mice were in the metabolic chambers, water intake volume, drinking frequency, voided urine volume, and voiding frequency were continuously recorded using OxyMax software at 5-min intervals. Cages were cleaned between the 24-h recording sessions to maintain hygiene. Data collected across consecutive 24-h monitoring periods were averaged to establish baseline values for the total 24-h cycle as well as for the distinct 12-h light (inactive) and 12-h dark (active) phases. Metabolic cage measurements were performed in 22 male WT, 14 female WT, 16 male *Panx1*^-/-^, and 16 female *Panx1*^-/-^ mice.

### Bladder Volume and Mucosal Area Measurements

After completing metabolic cage testing, mice were returned to their home cages and subsequently used for other studies. For mice utilized in *ex vivo* bladder studies, bladder filling volumes and mucosal areas were retrospectively compiled for the present study. In such studies, mice underwent isoflurane sedation (AErrane; Baxter, Deerfield, IL, USA) and were euthanized through cervical dislocation and exsanguination. Excised urinary bladders were transferred into oxygenated, ice-cold Krebs-bicarbonate solution (KBS, containing in mM: 118.5 NaCl, 4.2 KCl, 1.2 MgCl_2_, 23.8 NaHCO_3_, 1.2 KH_2_PO_4_, 11.0 dextrose, and 1.8 CaCl_2_; pH 7.4) for subsequent dissection. Bladder filling volume was measured by infusing physiological solution via a catheter inserted through the urethra, as described previously (12, 20), whereas bladder mucosal area was measured by opening the bladder longitudinally and pinning the mucosa flat onto the Sylgard-lined bottom of a dissecting dish filled with physiological solution. All WT mice tested in metabolic cages underwent *ex vivo* bladder measurements (*n* = 22 males and *n* = 14 females). Because only a subset of metabolic cage-tested *Panx1*^-/-^ mice underwent *ex vivo* bladder measurements (*n* = 6 males and *n* = 11 females for filling volume; *n* = 3 males and *n* = 11 females for mucosal area), these cohorts were supplemented with age- and sex-matched *Panx1*^-/-^ mice from parallel *ex vivo* studies to ensure adequate statistical power (final combined cohorts: *n* = 13 males and *n* = 15 females for filling volume; *n* = 10 males and *n* = 15 females for mucosal area). Notably, both the metabolic-cage-only subset and the combined cohort yielded the same statistically significant differences.

### Statistical Analysis

Statistical analyses were performed using GraphPad Prism 11 (GraphPad Software, San Diego, CA, USA). Data are presented as mean ± SD, with *n* representing the number of individual animals per group.

For metabolic cage parameters measured across light/dark phases within the same animals (consumed water volume, drinking frequency, voided urine volume, and voiding frequency during the 12-h light and 12-h dark phases; Figures 1A, B and 2A, B), data were analyzed by fitting a mixed-effects model using restricted maximum likelihood (REML) to accommodate unequal sample sizes across cohorts, with day/night phase (light vs. dark) as a fixed within-subjects factor, experimental group (WT male, WT female, *Panx1*^-/-^ male, and *Panx1*^-/-^ female) as a fixed between-subjects factor, and individual animal as a random factor, applying the Geisser–Greenhouse correction. In addition, three-way mixed-effects analyses (Phase × Genotype × Sex) were performed on the light- and dark-phase datasets to formally evaluate higher-order interactions across phase, genotype, and sex.

**Figure 1.**
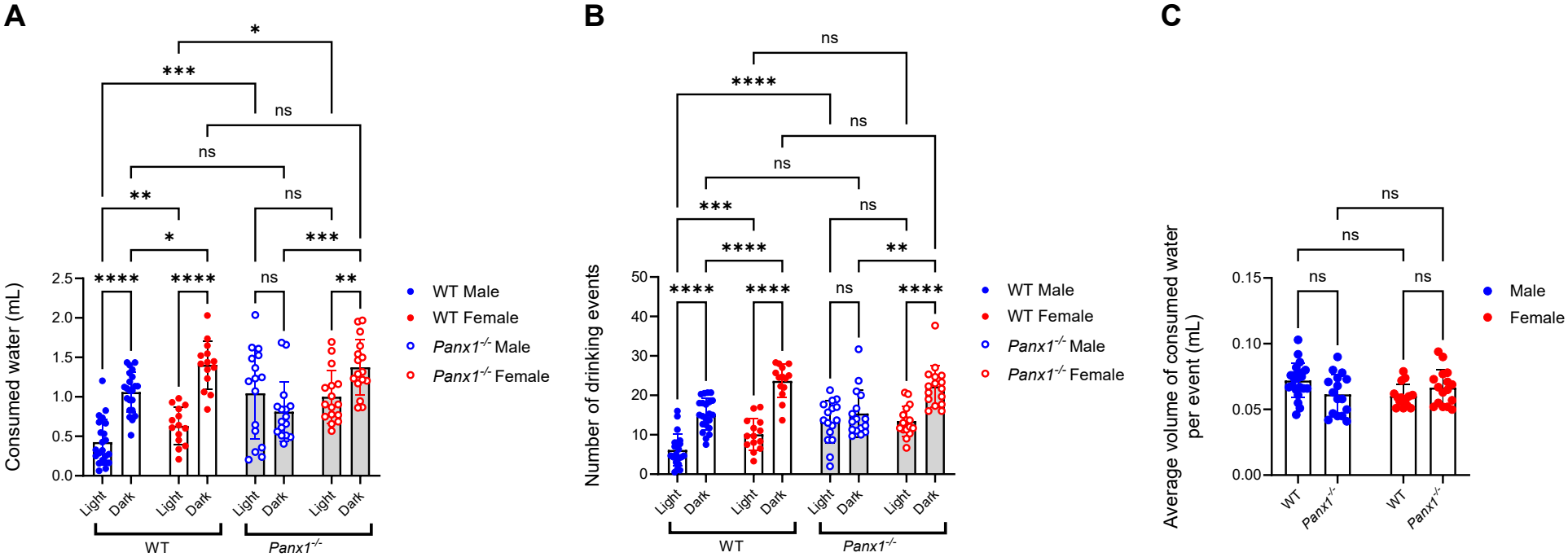
Light/dark water intake in wild-type (WT) and *Panx1*^-/-^ male and female mice. **(A)** Consumed water volume (mL) and **(B)** drinking frequency during the 12-h light and 12-h dark phases, and **(C)** average volume of consumed water per drinking event (mL) in WT male (*n* = 22), WT female (*n* = 14), *Panx1*^**-/-**^ male (*n* = 16), and *Panx1*^**-/-**^ female (*n* = 16) mice. Individual points represent single animals, and bars/error bars indicate mean ± SD. Data in **(A)** and **(B)** were analyzed using a REML mixed-effects model with Geisser–Greenhouse correction, and data in **(C)** were analyzed using a two-way ANOVA, followed by Tukey’s multiple comparisons test. *P* < 0.05, ^*^*P* < 0.01, ^**^*P* < 0.001, ^***^*P* < 0.0001 for indicated pairwise comparisons; ns, not significant. Main effects and interaction *P* values are reported in the Results.

Single-phase or 24-h derived metabolic cage endpoints, including average consumed water volume per drinking event (Figure 1C), average voided urine volume per micturition (Figure 2C), dark-to-light ratios of water consumption and urinary output (Figure 3A–D), and total 24-h voiding events (Figure 4B) as well as morphometric measurements, including body weight (Table 1), bladder mucosal area (Table 1), and bladder filling volume (Figure 4A), were analyzed using an ordinary full two-way ANOVA with genotype (WT vs. *Panx1*^-/-^) and sex (male vs. female) as independent factors, including the Genotype × Sex interaction term. All analysis models were followed by Tukey’s multiple comparisons test to assess pairwise differences among groups. Differences were considered statistically significant at *P* < 0.05.

**Table 1.**
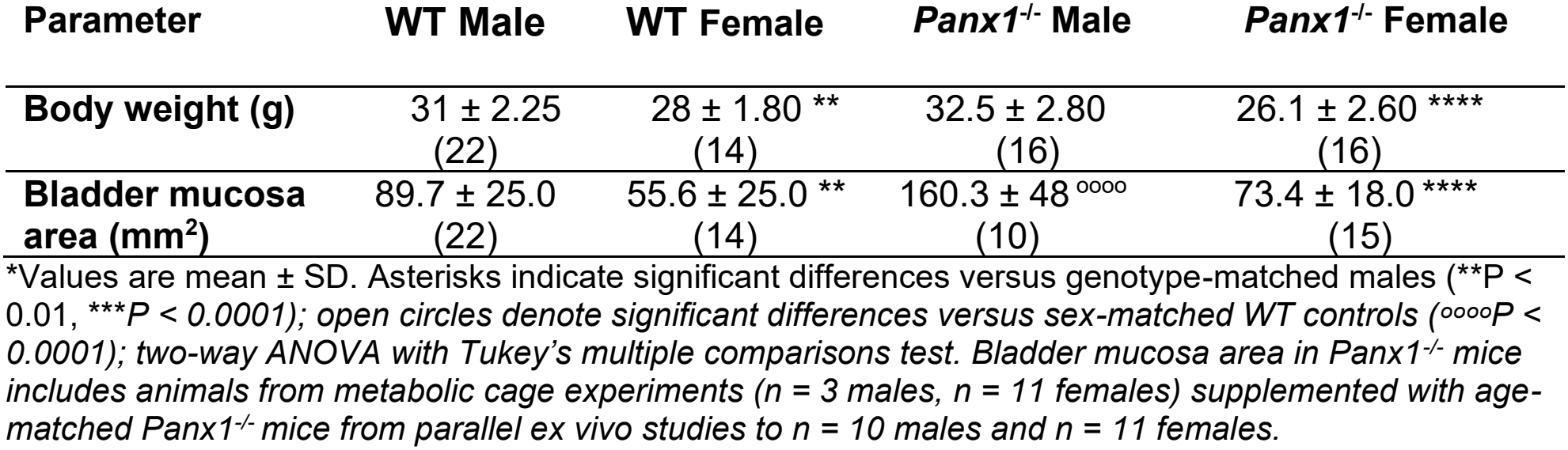
Body weight and bladder mucosa area in male and female WT and *Panx1*^*−*/*−*^ mice. Number of observations (*n*) is shown in parentheses.

**Figure 2.**
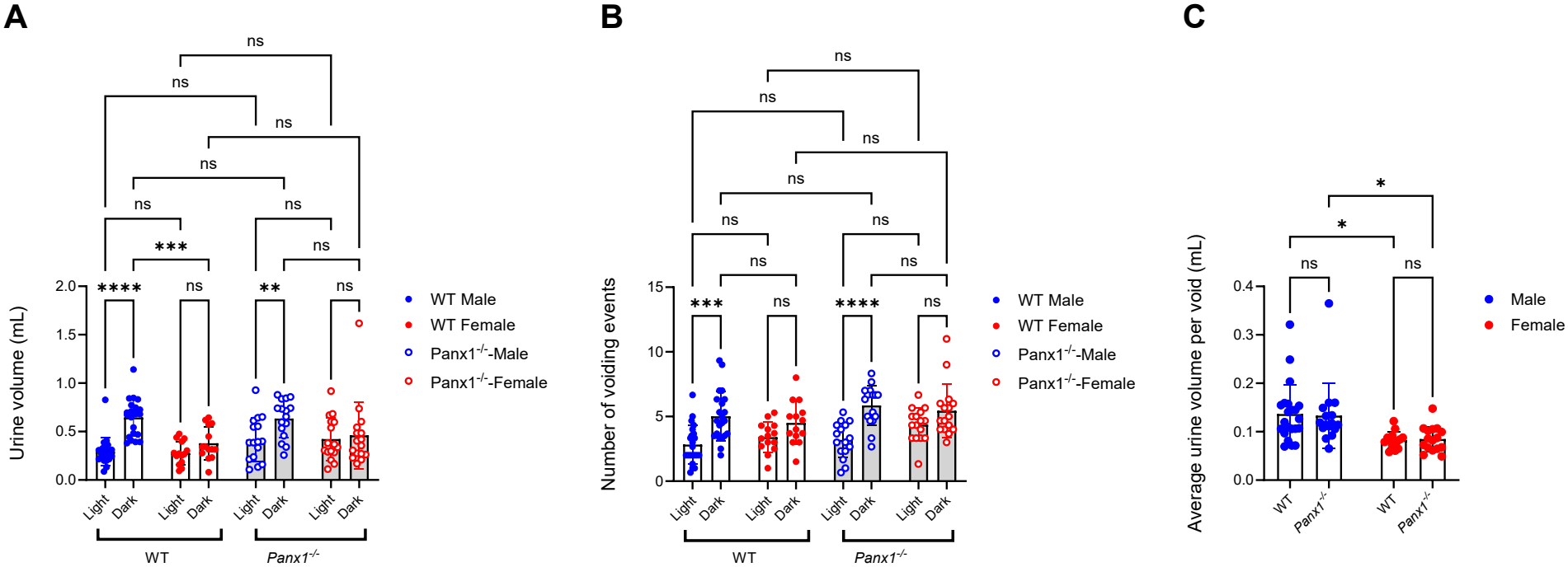
Light/dark urinary output in wild-type (WT) and *Panx1*^-/-^ male and female mice. **(A)** Urine volume (mL) and **(B)** voiding frequency during the 12-h light and 12-h dark phases, and **(C)** average urine volume per micturition (mL) in WT male (*n* = 22), WT female (*n* = 14), *Panx1*^**-/-**^ male (*n* = 16), and *Panx1*^**-/-**^ female (*n* = 16) mice. Individual points represent single animals, and bars/error bars indicate mean ± SD. Data in **(A)** and **(B)** were analyzed using a REML mixed-effects model with Geisser–Greenhouse correction, and data in **(C)** were analyzed using a two-way ANOVA, followed by Tukey’s multiple comparisons test. *P* < 0.05, ^*^*P* < 0.01, ^**^*P* < 0.001, ^***^*P* < 0.0001 for indicated pairwise comparisons; ns, not significant. Main effects and interaction *P* values are reported in the Results.

**Figure 3.**
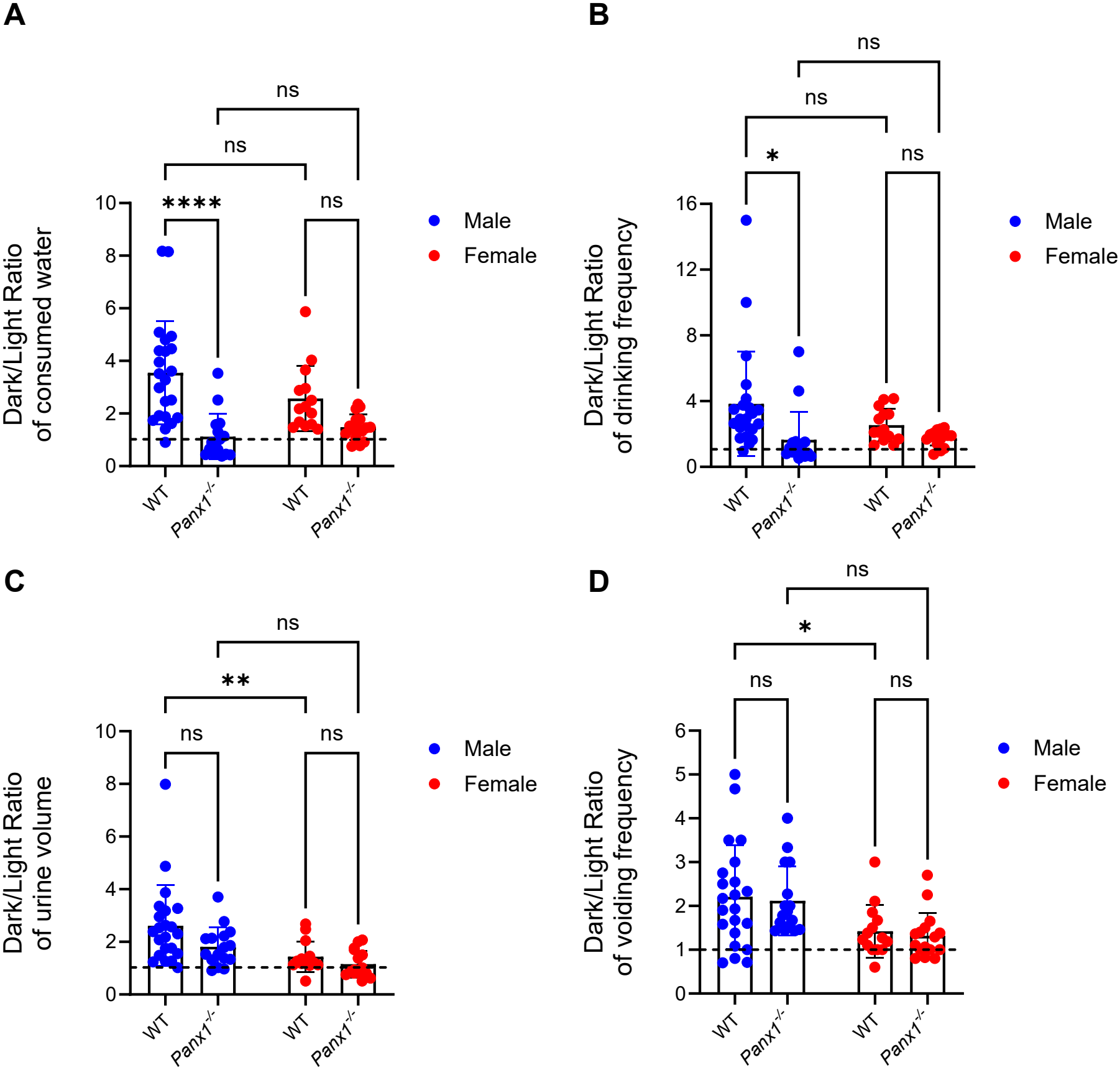
Diurnal ratios of water consumption and urinary output in wild-type (WT) and *Panx1*^-/-^ male and female mice. **(A)** Dark/light ratio of consumed water volume, **(B)** dark/light ratio of drinking frequency, **(C)** dark/light ratio of voided urine volume, and **(D)** dark/light ratio of voiding frequency during the 12-h light and 12-h dark phases in WT male (*n* = 22), WT female (*n* = 14), *Panx1*^**-/-**^ male (*n* = 16), and *Panx1*^**-/-**^ female (*n* = 16) mice. Individual points represent single animals, bars/error bars indicate mean ± SD, and dashed horizontal lines indicate a dark/light ratio of 1.0 (equal light- and dark-phase activity). All panels were analyzed using a two-way ANOVA, followed by Tukey’s multiple comparisons test. *P* < 0.05, ^**^*P* < 0.01, ^***^*P* < 0.0001 for indicated pairwise comparisons; ns, not significant. Main effects and interaction *P* values are reported in the Results.

**Figure 4.**
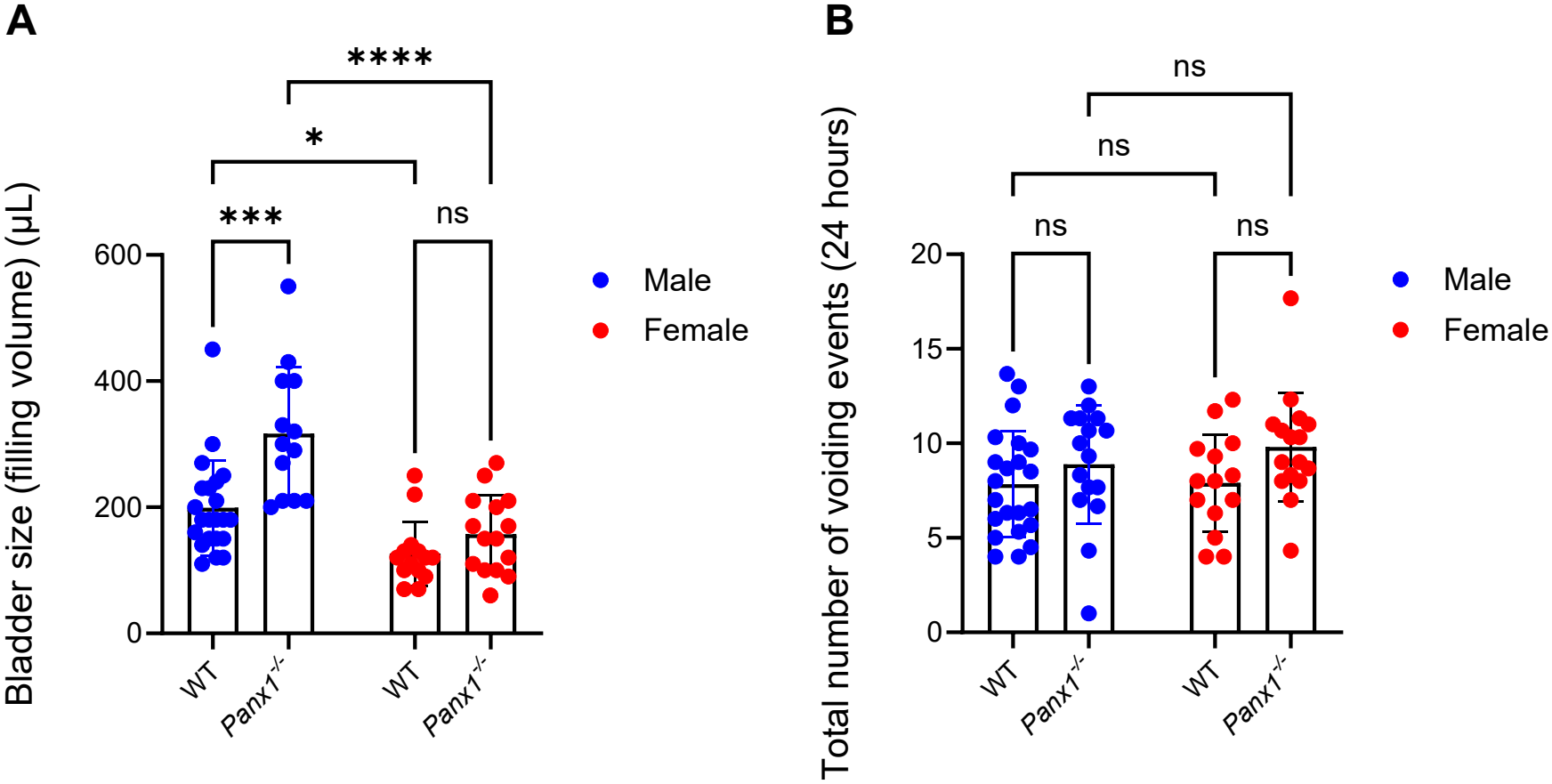
Bladder filling volume and 24-hour voiding frequency in wild-type (WT) and *Panx1*^-/-^ male and female mice. **(A)** Bladder filling volume (µL) in WT male (*n* = 22), WT female (*n* = 14), *Panx1*^**-/-**^ male (*n* = 13), and *Panx1*^**-/-**^ female (*n* = 15) mice, and **(B)** total number of voiding events over 24-h in WT male (*n* = 22), WT female (*n* = 14), *Panx1*^**-/-**^ male (*n* = 16), and *Panx1*^**-/-**^ female (*n* = 16) mice. Individual points represent single animals, and bars/error bars indicate mean ± SD. Both panels were analyzed using a two-way ANOVA, followed by Tukey’s multiple comparisons test. *P* < 0.05, ^**^*P* < 0.001, ^***^*P* < 0.0001 for indicated pairwise comparisons; ns, not significant. Main effects and interaction *P* values are reported in the Results.

## RESULTS

### 24-Hour Water Intake and Urinary Output

Over a complete 24-h cycle, female mice consumed more water and engaged in more drinking events than males regardless of genotype. Consistent with these observations, two-way ANOVA revealed significant main effects of genotype (*P* = 0.0073) and sex (*P* = 0.0005) on total water consumption, without a significant Genotype × Sex interaction (*P* = 0.8655; WT male: 1.48 ± 0.48 mL, *n* = 22; WT female: 2.01 ± 0.43 mL, *n* = 14; *Panx1*^-/-^ male: 1.89 ± 0.76 mL, *n* = 16; *Panx1*^-/-^ female: 2.38 ± 0.54 mL, *n* = 16; WT male vs. WT female, *P* = 0.0365). Likewise, total 24-h drinking frequency showed significant main effects of genotype (*P* = 0.0153) and sex (*P* < 0.0001), without a significant interaction (*P* = 0.1485; WT male: 21.3 ± 7.3; WT female: 33.8 ± 6.9, *P* < 0.0001 vs. WT male; *Panx1*^-/-^ male: 28.7 ± 8.9; *Panx1*^-/-^ female: 35.7 ± 7.1). In contrast, total urine output differed primarily by sex. Females voided less total urine despite consuming more water, reflected by a significant main effect of sex (*P* = 0.0166), no significant Genotype × Sex interaction (*P* = 0.5381), and only a non-significant trend toward a genotype effect (*P* = 0.0720; WT male: 0.94 ± 0.27 mL; WT female: 0.66 ± 0.28 mL; *Panx1*^-/-^ male: 1.05 ± 0.39 mL; *Panx1*^-/-^ female: 0.88 ± 0.52 mL; all pairwise *P* > 0.05).

### Day-Night Water Intake and Drinking Frequency

WT males and females exhibited a pronounced nocturnal increase in water intake, whereas this rhythm was absent in *Panx1*^-/-^ males but preserved in *Panx1*^-/-^ females (Figure 1A). Consistent with this observation, mixed-effects analysis revealed significant main effects of light/dark phase (*P* < 0.0001) and experimental group (*P* < 0.0001), as well as a significant Phase × Group interaction (*P* < 0.0001). Three-way analysis confirmed that *Panx1* deletion altered the diurnal distribution of water intake differently in males and females, as evidenced by a significant Phase × Genotype × Sex interaction (*P* = 0.0195). Post hoc comparisons showed that both WT males and WT females displayed robust nocturnal increases in water intake (*P* < 0.0001 for both). In contrast, *Panx1*^-/-^ males no longer exhibited a significant dark-phase increase (*P* > 0.05), owing primarily to elevated light-phase water consumption compared with WT males (*P* < 0.01). *Panx1*^-/-^ females retained a significant nocturnal increase in water intake (*P* < 0.01). A similar pattern was observed for drinking frequency (Figure 1B). Mixed-effects analysis demonstrated significant main effects of light/dark phase (*P* < 0.0001) and experimental group (*P* < 0.0001), as well as a significant Phase × Group interaction (*P* < 0.0001). Three-way analysis further revealed significant main effects of phase (*P* < 0.0001), genotype (*P* = 0.0154), and sex (*P* < 0.0001), together with significant Phase × Genotype (*P* < 0.0001) and Phase × Sex (*P* < 0.0001) interactions. Neither the Genotype × Sex (*P* = 0.1480) nor the Phase × Genotype × Sex (*P* = 0.3836) interaction was significant. Consistent with the water intake data, post hoc testing demonstrated that *Panx1* deletion abolished the normal nocturnal increase in drinking events in males (*P* > 0.05) because of elevated light-phase drinking frequency (*P* < 0.001 vs. WT males), whereas *Panx1*^-/-^ females maintained a robust nocturnal increase in drinking frequency (*P* < 0.0001).

Two-way ANOVA of average water volume consumed per drinking event (Figure 1C) revealed a significant Genotype × Sex interaction (*P* = 0.0111), without significant main effects of genotype (*P* = 0.4994) or sex (*P* = 0.3134), indicating a significant Genotype × Sex interaction despite the absence of significant pairwise differences.

### Day-Night Urinary Output and Voiding Frequency

Day-night patterns of urinary output remained evident despite the altered drinking behavior observed in male *Panx1*^-/-^ mice (Figure 2).

For voided urine volume (Figure 2A), mixed-effects analysis revealed significant main effects of light/dark phase (*P* < 0.0001) and experimental group (*P* = 0.0107), together with a significant Phase × Group interaction (*P* = 0.0182). Three-way analysis demonstrated significant main effects of phase (*P* < 0.0001) and sex (*P* = 0.0166), a trend toward a genotype effect (*P* = 0.0698), and significant Phase × Sex (*P* < 0.0001) and Phase × Genotype (*P* = 0.0434) interactions. Neither the Genotype × Sex (*P* = 0.5428) nor the Phase × Genotype × Sex (*P* = 0.4355) interaction was significant. Post hoc analysis demonstrated that both WT (*P* < 0.0001) and *Panx1*^-/-^ (*P* < 0.01) males voided significantly more urine during the dark phase than during the light phase. In contrast, females of both genotypes exhibited smaller, non-significant diurnal differences (*P* > 0.05). Dark-phase urine volume was lower in WT females than WT males (*P* < 0.001).

For voiding frequency (Figure 2B), mixed-effects analysis revealed significant main effects of light/dark phase (*P* < 0.0001) and experimental group (*P* = 0.0387), without a significant Phase × Group interaction (*P* = 0.1235). Three-way analysis demonstrated significant main effects of phase (*P* < 0.0001) and genotype (*P* = 0.0255), together with a significant Phase × Sex interaction (*P* = 0.0012). The main effect of sex (*P* = 0.5441), as well as the Phase × Genotype (*P* = 0.5805), Genotype × Sex (*P* = 0.6032), and Phase × Genotype × Sex (*P* = 0.5180) interactions, were not significant. Consistent with preservation of urinary rhythmicity, post hoc testing confirmed a significant nocturnal increase in voiding frequency in both WT (*P* < 0.001) and *Panx1*^-/-^ (*P* < 0.0001) males.

Finally, average urine volume per void (Figure 2C) demonstrated a significant main effect of sex (*P* < 0.0001), with females voiding smaller volumes per micturition than males in both WT (*P* < 0.05) and *Panx1*^-/-^ (*P* < 0.05) cohorts. No significant effect of genotype (*P* = 0.9643) or Genotype × Sex interaction (*P* = 0.8273) was observed.

### Dark-to-Light Ratios of Drinking and Voiding Parameters

To quantify diurnal variations within individual animals, dark/light ratios were calculated for drinking and voiding parameters (Figure 3). These analyses confirmed a loss of drinking rhythmicity in *Panx1*^-/-^ males while demonstrating relative preservation of urinary output rhythms.

The dark/light ratio of consumed water volume (Figure 3A) exhibited a significant main effect of genotype (*P* < 0.0001) and a significant Genotype × Sex interaction (*P* = 0.0478), without a significant main effect of sex (*P* = 0.3585). Post hoc comparisons demonstrated that the ratio was significantly reduced in *Panx1*^-/-^ males compared with WT males (*P* < 0.0001), approaching unity and indicating loss of normal nocturnal predominance, whereas females were unaffected (*P* > 0.05).

Similarly, the dark/light ratio of drinking frequency (Figure 3B) showed a significant main effect of genotype (*P* = 0.0046), without significant effects of sex (*P* = 0.2472) or a Genotype × Sex interaction (*P* = 0.1704). This effect was driven primarily by a reduction in *Panx1*^-/-^ males relative to WT males (*P* < 0.05).

In contrast, the dark/light ratio of voided urine volume (Figure 3C) demonstrated a significant main effect of sex (*P* = 0.0329) and a significant Genotype × Sex interaction (*P* = 0.0005), without a significant main effect of genotype (*P* = 0.3024). WT males exhibited a higher dark/light urine output ratio than WT females (*P* < 0.01), whereas this sex difference was attenuated in *Panx1*^-/-^ mice (*P* > 0.05 between *Panx1*^-/-^ males and females). Finally, the dark/light ratio of voiding frequency (Figure 3D) revealed a significant main effect of sex (*P* = 0.0004), with no significant effect of genotype (*P* = 0.6510) or Genotype × Sex interaction (*P* = 0.9790). Males exhibited a greater nocturnal predisposition in voiding frequency than females in both WT (*P* < 0.01) and *Panx1*^-/-^ (*P* < 0.01) cohorts.

### Body Weight, Bladder Morphology, and 24-Hour Voiding Frequency

Two-way ANOVA of body weight (Table 1) revealed a significant main effect of sex (*P* < 0.0001) and a significant Genotype × Sex interaction (*P* = 0.0051), with no significant main effect of genotype (*P* = 0.6950), reflecting lower body weights in females than in males across both WT (*P* = 0.0032) and *Panx1*^-/-^ (*P* < 0.0001) cohorts.

In contrast to the behavioral findings, *Panx1* deletion produced significant male-specific changes in bladder morphology. Two-way ANOVA of bladder mucosal area (Table 1) demonstrated significant main effects of genotype (*P* < 0.0001) and sex (*P* < 0.0001), together with a significant Genotype × Sex interaction (*P* = 0.0010). This effect was driven by a ∼79% increase in bladder mucosal area in *Panx1*^-/-^ males compared with WT males (*P* < 0.0001), whereas *Panx1*^-/-^ females did not differ from WT females (*P* = 0.3429). Similarly, bladder filling volume (Figure 4A) exhibited significant main effects of genotype (*P* = 0.0003) and sex (*P* < 0.0001), together with a significant Genotype × Sex interaction (*P* = 0.0269). *Panx1*^-/-^ males displayed substantially larger bladder filling volumes than both WT males (*P* = 0.0002) and *Panx1*^-/-^ females (*P* < 0.0001), whereas WT and *Panx1*^-/-^ females did not differ (*P* = 0.6863).

Despite these marked structural changes, total 24-h voiding frequency remained broadly similar across groups (Figure 4B). Although two-way ANOVA detected a modest main effect of genotype (*P* = 0.0388), neither the main effect of sex (*P* = 0.4903) nor the Genotype × Sex interaction (*P* = 0.5442) was significant. Furthermore, post hoc comparisons revealed no significant differences among groups (*P* > 0.05 for all comparisons), indicating that no statistically significant differences in total 24-h voiding frequency were detected despite the marked increases in bladder size and capacity observed in male *Panx1*^-/-^ mice.

## DISCUSSION

The present study provides the first comprehensive characterization of light-phase and dark-phase drinking and voiding behavior in male and female wild-type (WT) and *Panx1*^-/-^ mice. By combining continuous metabolic cage monitoring with *ex vivo* bladder morphometry, we identified three principal findings. First, constitutive *Panx1* deletion disrupted the normal day-night organization of drinking behavior selectively in male mice, associated with increased light-phase water intake and drinking frequency. Second, *Panx1* deletion produced significant male-specific increases in bladder filling volume and mucosal area. Third, despite these behavioral and structural changes, 24-hour rhythms of urinary output remained largely preserved.

Together, these findings identify PANX1 as a sex-dependent regulator of drinking behavior and bladder size and demonstrate that substantial alterations in fluid intake patterns and bladder morphology can occur with comparatively modest changes in urinary output.

### Sexual Dimorphism in Fluid Intake and Urinary Output

Several baseline sex differences were apparent independent of genotype. Female mice of both genotypes generally consumed larger amounts of water and more frequently than males, particularly during the dark phase. These observations are in accord with other studies showing that female rodents generally consume more water than male rodents (21, 22). It has been suggested that this phenotype might be associated with higher nocturnal baseline motor activity of female mice (23, 24) and/or with differences in hormonal regulation of water balance between males and females (25). Moreover, the observation that drinking rhythmicity was disrupted in males but largely maintained in females (discussed below) further suggests that PANX1-dependent regulation of fluid intake differs between sexes. Although the female mice consumed more water and exhibited more drinking events over 24-h than males, they voided less total urine and smaller volumes per micturition. An additional sex difference emerged in the temporal organization of urinary output: while males of both genotypes maintained significant dark-phase predominance of urine volume and voiding frequency, females displayed comparatively weak diurnal variation in these measures. This pattern was reflected in the dark-to-light ratio analyses, which demonstrated consistently lower urinary output and voiding frequency ratios in females. Although the mechanisms responsible for these differences were not investigated, the findings indicate that sex-dependent variation in diurnal water intake pattern and urinary behavior is at least as prominent as many of the genotype-dependent effects observed in the present study. These observations further underscore the importance of evaluating both sexes when assessing integrative regulation of fluid balance and micturition (26, 27). Indeed, several genotype-dependent effects identified here would have been difficult to detect without explicit consideration of sex as a biological variable.

### Panx1 Deletion Disrupts 24-Hour Drinking Behavior in Male Mice

A central finding of this study is that *Panx1* deletion altered the temporal organization of drinking behavior in a sex-dependent manner. In accordance with well-established nocturnal behavior of rodents (28), the present study demonstrated that wild-type mice consumed greater volumes of water and displayed higher number of drinking events during the dark phase than the light phase. However, *Panx1*^-/-^ males no longer demonstrated a significant dark-phase increase in either parameter. Importantly, total daily water consumption remained relatively preserved. Thus, the primary effect of *Panx1* deletion was not a reduction in overall water intake but rather a redistribution of drinking behavior across the light-dark cycle. Interestingly, the loss of diurnal rhythmicity in water consumption in *Panx1*^-/-^ male mice appeared to result from increased drinking activity during the light phase rather than diminished water consumption during the dark phase. The mechanisms responsible for the altered drinking phenotype are currently unclear. One possibility is that the increased light-phase drinking activity observed in *Panx1*^-/-^ male mice reflects altered behavioral organization during the normally inactive period rather than a primary change in thirst regulation or fluid homeostasis. The present study did not directly monitor locomotor activity and sleep-wake behavior of the mice and therefore, it did not determine whether the observed changes in drinking behavior were associated with alterations in activity patterns. Other investigators have carried out such studies and the reports were rather controversial: while earlier studies had suggested higher wakefulness with reduced slow-wave sleep and increased movement activity of global *Panx1* knockout mice (29, 30), later studies by the same group reported no changes in sleep/wake and locomotor activity functions in *Panx1*^*-/-*^ mice (sex was unspecified) (31). Nevertheless, the finding that the phenotype was driven predominantly by increased light-phase drinking rather than reduced dark-phase drinking suggests a shift in the normal temporal distribution of behavioral activity rather than a generalized suppression of water intake.

The present results establish PANX1 as a contributor to normal drinking rhythmicity in male mice but do not identify the mechanisms responsible for this phenotype. PANX1 is broadly expressed throughout multiple tissues involved in physiological regulation and intercellular signaling, making it difficult to determine from the current experiments whether the observed behavioral changes arise from central, peripheral, developmental, or integrated systemic mechanisms. Because circadian clock function, neuroendocrine signaling, sleep-wake behavior, and osmoregulatory pathways were not assessed directly, the present findings should be interpreted primarily as defining a previously unrecognized behavioral phenotype associated with *Panx1* deficiency. Furthermore, the significant Phase × Genotype × Sex interaction for water intake in *Panx1*^*-/-*^ mice indicates that biological sex is an important determinant of how *Panx1* deletion alters day-night drinking behavior. Because PANX1 is expressed in both central and peripheral tissues involved in fluid balance, the phenotype could arise from multiple interacting pathways (32). Understanding these mechanisms was beyond the scope of the present study.

### Male-Specific Increases in Bladder Capacity and Morphology

In addition to altering drinking behavior, *Panx1* deletion produced significant male-specific changes in bladder morphology. Both bladder filling volume and bladder mucosal area were increased in *Panx1*^-/-^ males, whereas females exhibited little or no genotype-dependent change. These findings identify a previously unrecognized association between constitutive *Panx1* deletion and increased bladder capacity in male mice.

The mechanisms underlying this structural phenotype remain uncertain. PANX1 is highly expressed within the bladder mucosa and contributes to mechanosensitive ATP release (10, 11), suggesting that altered purinergic signaling may influence long-term adaptation of bladder function or structure. The current data do not establish whether the observed increase in bladder size reflects altered urothelial function, modified sensory signaling, bladder wall remodeling, developmental adaptations associated with constitutive gene deletion, or other mechanisms driven by a deficit in extracellular ATP or its metabolites. Regardless of the underlying cause, the magnitude and sex specificity of the bladder phenotype indicate that PANX1 contributes to processes influencing bladder size and possibly bladder capacity under physiological conditions.

### Drinking Behavior, Bladder Size, and Urinary Output Are Not Altered in Parallel

A key finding of this study is that alterations in drinking behavior, bladder morphology, and urinary output did not occur in parallel. Despite the alterations in drinking behavior, urinary output remained remarkably stable across genotypes. Male mice of both strains exhibited greater urine volume and higher voiding frequency during the dark phase than during the light phase, demonstrating preservation of a diurnal rhythm of urinary output. By comparison, female mice of both strains exhibited little day-night variation in either urine volume or voiding frequency. Importantly, however, genotype-dependent differences in urinary output were minimal: neither urine volume nor voiding frequency differed substantially between wild-type and *Panx1*^*-/-*^ animals despite the clear differences in drinking behavior. These findings indicate that alterations in the temporal pattern of fluid intake do not necessarily result in proportional changes in urinary elimination. Fluid intake determines urine production and bladder filling, whereas voiding frequency and voided volume reflect the integrated regulation of urine production, bladder storage, mechanosensory signaling, and micturition (33–35). Therefore, dissociation between water consumption and urinary output is physiologically plausible because urinary output is regulated not only by water intake but also by multiple physiological processes operating across the kidney, neuroendocrine systems, and lower urinary tract. The present data do not identify which of these mechanisms maintain urinary rhythmicity in *Panx1*^-/-^ mice. Nevertheless, it demonstrates that substantial shifts in drinking behavior and bladder capacity can occur without proportional disruption of day-night voiding patterns. The present findings also suggest that PANX1 influences mechanisms governing the timing of water consumption more strongly than those regulating basal urinary output.

### Limitations

Several limitations of the present study should be acknowledged. First, locomotor activity and sleep-wake behavior were not directly monitored. Thus, it was not possible to determine whether the altered temporal organization of water consumption observed in *Panx1*-deficient male mice reflects changes in diurnal regulation, behavioral activity, or both. Second, urine output was evaluated at the whole-animal level and therefore did not permit determination of the relative contributions of renal and lower urinary tract mechanisms to the observed phenotypes. Third, because a constitutive knockout model was used, developmental adaptations and compensatory mechanisms may have influenced the physiological responses observed in adult mice. Fourth, although PANX1 is best known as a mediator of ATP release and purinergic signaling, the present study was not designed to identify specific molecular pathways responsible for the observed behavioral phenotype and, therefore, the potential contributions of altered purinergic signaling within the bladder, kidney, or central nervous system remain to be determined. Finally, several physiological systems that may influence fluid balance were not examined directly, including plasma osmolality, hormone levels, or renal function. Future studies incorporating various measurements of fluid homeostasis, hormone levels, renal function, sleep-wake behavior, and circadian clock activity, together with direct assessments of bladder sensory signaling and cystometric function, will be important for defining the mechanisms underlying the sex- and gene-dependent phenotypes identified here.

### Physiological Significance

In summary, constitutive *Panx1* deletion disrupts normal day-night drinking behavior and increases bladder capacity selectively in male mice while producing comparatively modest effects on urinary output rhythms. These findings identify PANX1 as a sex-dependent regulator of the temporal organization of fluid intake and bladder capacity and demonstrate that drinking behavior, bladder morphology, and urinary output can be differentially affected by loss of PANX1 signaling. More broadly, the results underscore the importance of incorporating both sexes and full light-dark cycle analyses when investigating purinergic signaling and lower urinary tract physiology.

## Author Contributions

MBP (investigation, methodology, data curation, data analysis, writing original draft, review & editing); VMY (conceptualization, data curation, formal analysis, funding acquisition, project administration, resources, supervision, visualization, writing original draft, review & editing).

**Graphical Abstract: PANX1 is a sex-dependent regulator of the temporal organization of fluid intake and bladder capacity. Fluid intake and urine output are not altered in parallel by Panx1 deletion**. Created in BioRender. Mutafova-Yambolieva, V. (2027) https://BioRender.com/xgpn7pu

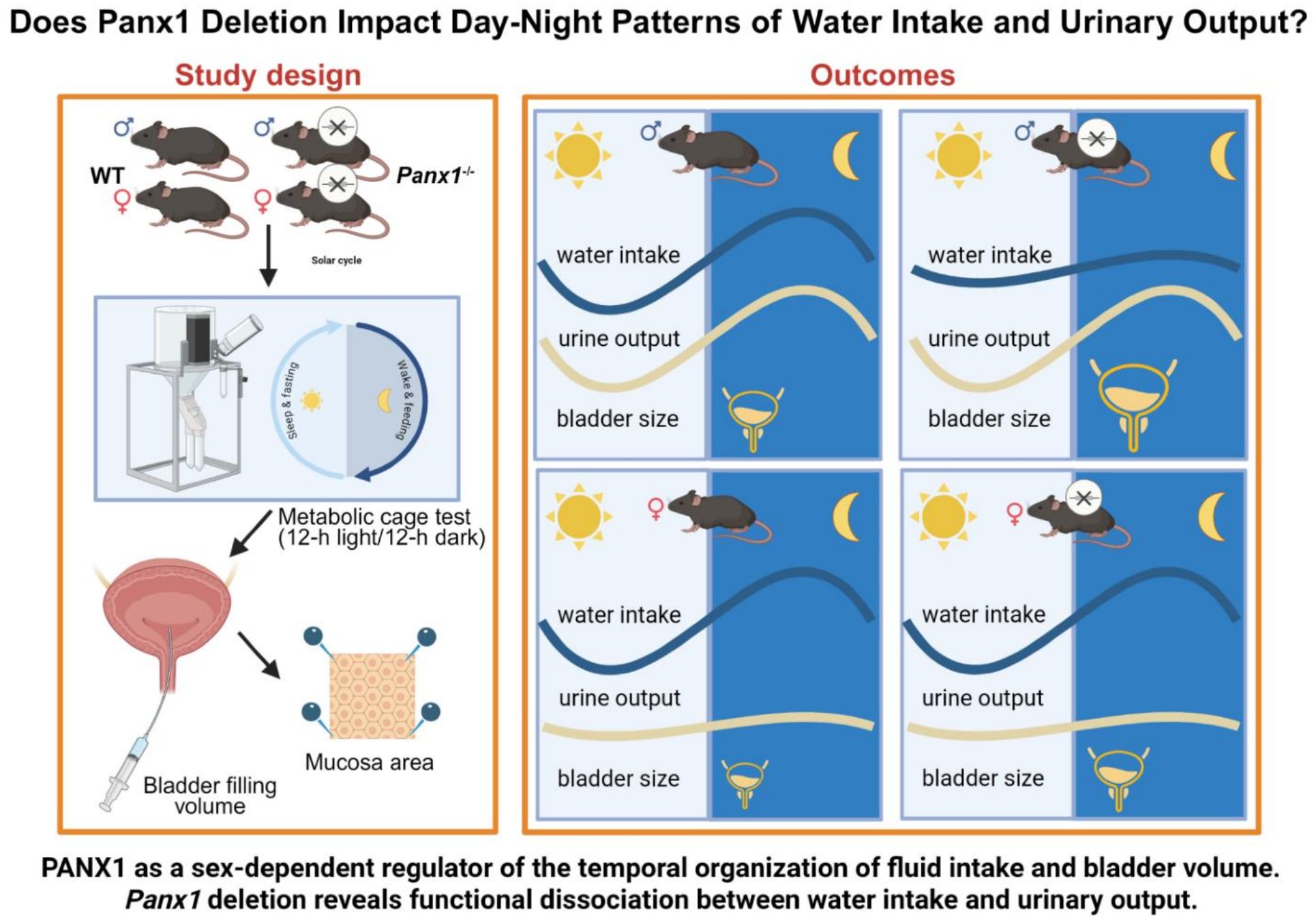

